# Vinexin α-phosphatidic acid interaction through an amphipathic helix is necessary for vinexin α localization and function

**DOI:** 10.64898/2026.12.06.771532

**Authors:** Hiroshi Tachibana, Yusuke Itoh, Kazuki Kamada, Hiroki Nakanishi, Kazumitsu Ueda, Yasuhisa Kimura, Noriyuki Kioka

**Author notes:** Address correspondence to Noriyuki Kioka, Ph.D., Division of Applied Life Sciences, Graduate School of Agriculture, Kyoto University, Sakyo, Kyoto 606-8502, Japan.

## Abstract

Extracellular matrix (ECM) stiffness regulates cellular behaviors through focal adhesions (FAs). Vinexin α (also known as SORBS3) is a FA scaffold protein that is involved in sensing ECM stiffness by modulating the conformational change of vinculin. Although vinexin α localizes to the plasma membrane and is enriched in detergent-resistant membrane fractions upon cell adhesion to stiff ECM, the mechanism governing its membrane localization has remained unclear. In this study, using lipid strip and liposome co-sedimentation assays, we demonstrate that vinexin α directly and specifically interacts with phosphatidic acid (PA). This interaction requires the predicted amphipathic helix H1 located within the sorbin homology (SoHo) domain of vinexin α. Lipidomic analysis confirmed a higher PA/PC ratio in the FA-rich fraction compared to total cellular membranes. PA binding stabilizes vinexin α localization at FAs by decreasing its turnover rate. Furthermore, the vinexin α-PA interaction promotes the nuclear translocation of Yes-associated protein (YAP) and transcriptional coactivator with a PDZ-binding motif (TAZ) in a Hippo pathway-independent manner. Collectively, our findings reveal a novel role for PA as an active regulatory lipid that controls both the dynamics and mechanosensitive signaling functions of vinexin α at FAs.

**Summary statement:** Vinexin α, a focal adhesion (FA) protein, interacts with phosphatidic acid. Their interaction promotes stable localization of vinexin α at FAs and YAP/TAZ translocation into the nuclei.

## Introduction

Extracellular matrix (ECM) functions as a microenvironment around cells and modulates cellular behaviors (Engler et al., 2006; Wang et al., 2000). Focal adhesions (FAs) are supramolecular protein complexes mediating the cell adhesion to ECM and sensing extracellular microenvironments. FAs consist of more than 200 proteins including mechanosensing and signaling proteins to regulate cell differentiation, proliferation, and migration (Horton et al., 2016). In addition to accumulation of specific proteins, the plasma membrane within FAs exhibits distinct property compared to the membrane outside FAs (Gaus et al., 2006; Geiger, 1982). The FA membrane is highly-ordered and lipid raft-like membrane enriched in cholesterol, sphingomyelin, and phosphatidylcholine (PC) with saturated acyl chains (Gaus et al., 2006; Tachibana et al., 2023). Phosphatidylinositol 4,5-bisphosphate (PI(4,5)P_2_) is also supposed to be accumulated in FA membrane since phosphatidylinositol phosphate kinase type 1γ is recruited to FA by binding to talin (Di Paolo et al., 2002; Ling et al., 2002). Some of FA proteins are found in lipid raft fraction (Nagasato et al., 2017; Wang et al., 2013), or bind to PI(4,5)P_2_ (Huttelmaier et al., 1998; Saltel et al., 2009). Talin and vinculin bind to PI(4,5)P_2_, inducing conformational changes that enhance their affinity for actin and other focal adhesion (FA) proteins. (Burridge and Feramisco, 1980; Ciobanasu et al., 2014; del Rio et al., 2009; Hemmings et al., 1996). However, the physiological significance of FA protein-membrane lipid interaction is not fully understood.

Vinexin α (also known as SORBS3) is a FA-localized scaffold protein involved in sensing and responding to ECM stiffness. As a member of the SORBS family, vinexin α possesses a sorbin homology (SoHo) domain and three Src homology 3 (SH3) domains (Kioka et al., 1999). In response to a rigid ECM, vinexin α binds to vinculin through a process dependent on actomyosin contractility, thereby promoting the vinculin closed-to-open conformational switch (Omachi et al., 2017; Yamashita et al., 2014). This structural activation subsequently promotes cell migration (Yamashita et al., 2014) and induces the nuclear translocation of Yes-associated protein (YAP) and transcriptional coactivator with a PDZ-binding motif (TAZ) to drives the stiffness-dependent differentiation of mesenchymal stem cells (Ichikawa et al., 2017; Kuroda et al., 2018).

Biochemical experiments have demonstrated that vinexin α is enriched in the plasma membrane fraction, particularly in detergent-resistant membrane fractions, commonly referred to as lipid raft fractions (Nagasato et al., 2017). Distribution to the lipid raft fraction is regulated by intracellular tension and stiffness of ECM, indicating the critical role of the membrane localization of vinexin α in cell response to ECM stiffness. Because vinexin α lacks transmembrane domains, it must associate with membrane lipids either directly or indirectly via interactions with membrane-associated proteins. Although vinexin α interacts with flotillin-1 (Kimura et al., 2001), a membrane protein highly enriched in lipid rafts, it remains localized to the membrane fraction even in the absence of flotillin-1 expression (Nagasato et al., 2017). Furthermore, a mutant lacking the ability to interact with vinculin still localizes to the lipid raft fraction (Nagasato et al., 2017), indicating that neither interaction is essential for the membrane anchoring of vinexin α. Instead, these findings strongly suggest the alternative possibility of a direct lipid-binding mechanism.

Here, we show that purified vinexin α specifically interacts with phosphatidic acid (PA) using lipid strip and liposome co-sedimentation assays. We identified that an amphipathic helix named H1 in the SoHo domain is necessary for vinexin α to interact with PA. Vinexin α turnover at FAs was low when phospholipase D2 (PLD2), an enzyme that catalyzes the conversion of phosphatidylcholine (PC) to PA was active. Furthermore, the vinexin α–PA interaction facilitates nuclear localization of YAP/TAZ. Collectively, these findings identify PA as a novel regulatory molecule that promotes vinexin α localization and functional activity.

## Results

### Vinexin α interacts specifically with phosphatidic acid

Although vinexin α has been detected in the plasma membrane fraction, particularly in the lipid raft fractions (Nagasato et al., 2017), the mechanism of vinexin α localization to the plasma membrane remains unknown. Here, we hypothesized that vinexin α directly interacts with membrane lipids. To examine this hypothesis, we purified vinexin α Δ156, which lacks 156 residues from the N-terminus but has a similar function (Yamashita et al., 2014), instead of wild-type proteins to prevent degradation from *E. coli* (Supplementary Fig. S1A) and examined lipid binding using a Membrane Lipid Strip. We found that purified vinexin α Δ156 was detected on phosphatidic acid (PA) but not on phosphatidylcholine (PC), the most abundant lipid in cells, as well as other anionic lipids, including phosphatidylserine (PS), phosphatidylglycerol (PG), and PI(4,5)P_2_ (Fig. 1A). We also observed the dose-dependent interaction of vinexin α Δ156 with PA but not with PG or PS (Fig. 1B). In addition, vinexin β, a splicing variant lacking the N-terminal half of vinexin α (see Fig. 2A), did not show the interaction with PA, consistent with previous observation that vinexin α was distributed to lipid rafts more efficiently than vinexin β (Nagasato et al., 2017). These observations indicate that vinexin α Δ156 specifically interacts with PA.

**Figure 1.**
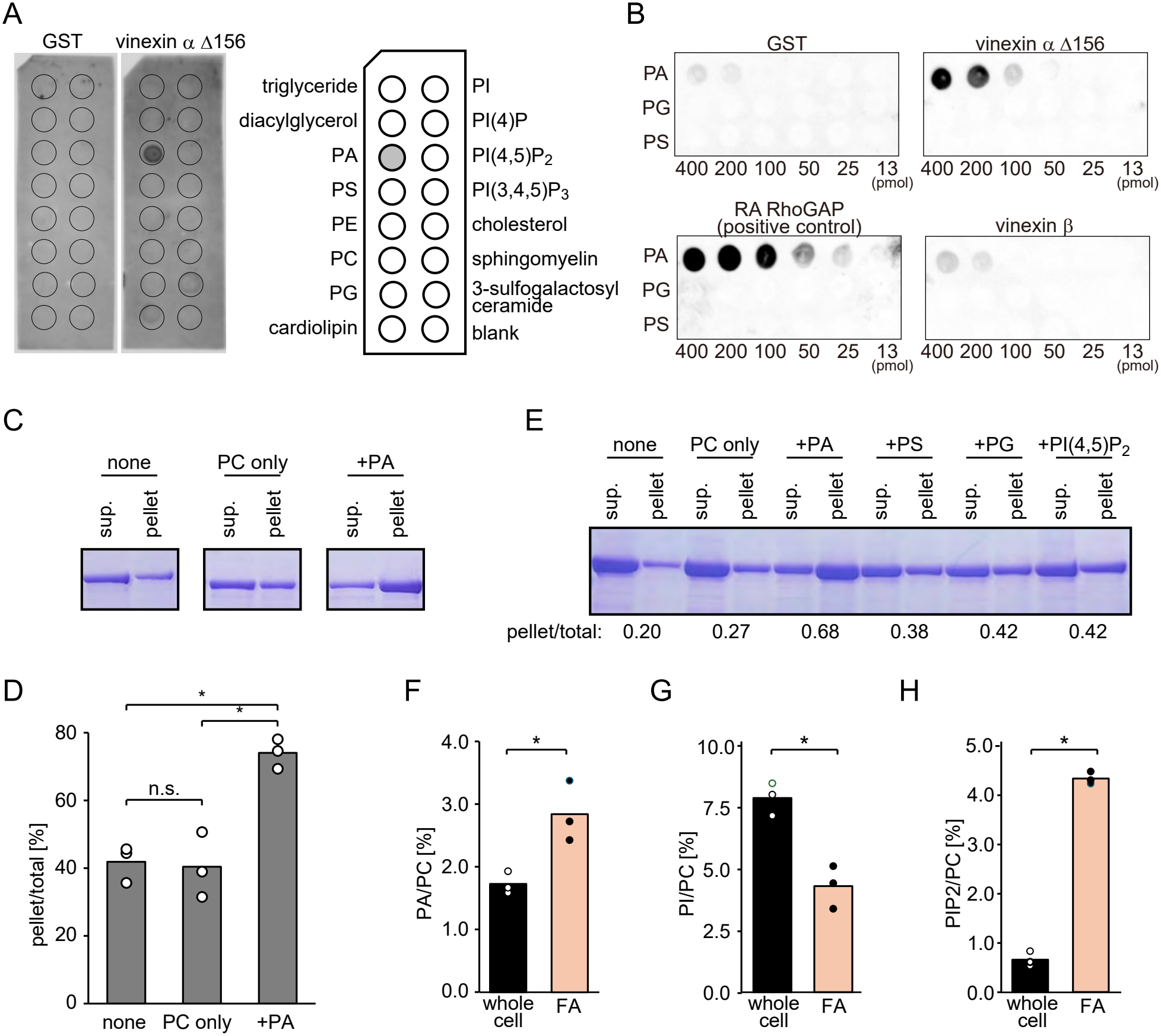
Vinexin α interacts with phosphatidic acid specifically. **(A)** Lipid-binding assay of vinexin α Δ156 using Membrane Lipid Strip. Vinexin α Δ156 purified from *E. coli* was incubated with a Membrane Lipid Strip, followed by western blotting (left). A schematic diagram of Membrane Lipid Strip is shown on the right. PA: phosphatidic acid, PS: phosphatidylserine, PE: phosphatidylethanolamine, PC: phosphatidylcholine, PG: phosphatidylglycerol, PI: phosphatidylinositol, PI(4)P: phosphatidylinositol 4-phosphate, PI(4,5)P_2_: phosphatidylinositol 4,5-bisphosphate, and PI(3,4,5)P_3_: phosphatidylinositol 3,4,5-trisphosphate. (**B)** Lipid-binding assay of vinexins using Membrane Lipid Strip. Indicated proteins purified from *E. coli* were incubated with Membrane Lipid Strips. RA-RhoGAP was used as a positive control for PA-binding. (**C-E)** Liposome co-sedimentation assay of vinexin α Δ156 purified from FreeStyle 293-F cells. Vinexin α Δ156 was incubated with PC liposome or 20 % (w/w) PA/PC liposome (C, D), and 20 % (w/w) PA/PC, PG/PC, PS/PC, or PI(4,5)P_2_/PC liposomes (E), followed by ultracentrifugation. Lipid-binding abilities of vinexin α Δ156 were quantified as the ratio of vinexin α Δ156 in pellet fractions relative to total vinexin α Δ156 (D). The numbers at the bottom indicate the pellet-to-total ratios from the representative experiment shown (E). Similar results were obtained in two independent experiments. **(F-H)** LC-MS/MS analysis of lipid extracts. FA-rich fraction (FA) and whole cell fraction were obtained from WT MEFs seeded on FN-coated dishes, followed by lipid extraction. Extracted lipids were subjected to LC-MS/MS. Relative amounts of PA (F), PI (G), or PIP2 (H) molecules to PC molecules were calculated for both FA and whole cell fractions. Quantitative comparison of PA species with variable acyl chain composition is shown in Supplementary Fig S1F. The P-values were calculated with a Tukey’s post-hoc test (D) and Student’s T-tests (F-H). n=3, n.s., not significant, *, p<0.05. Data are representative of at least two independent experiments.

**Figure 2.**
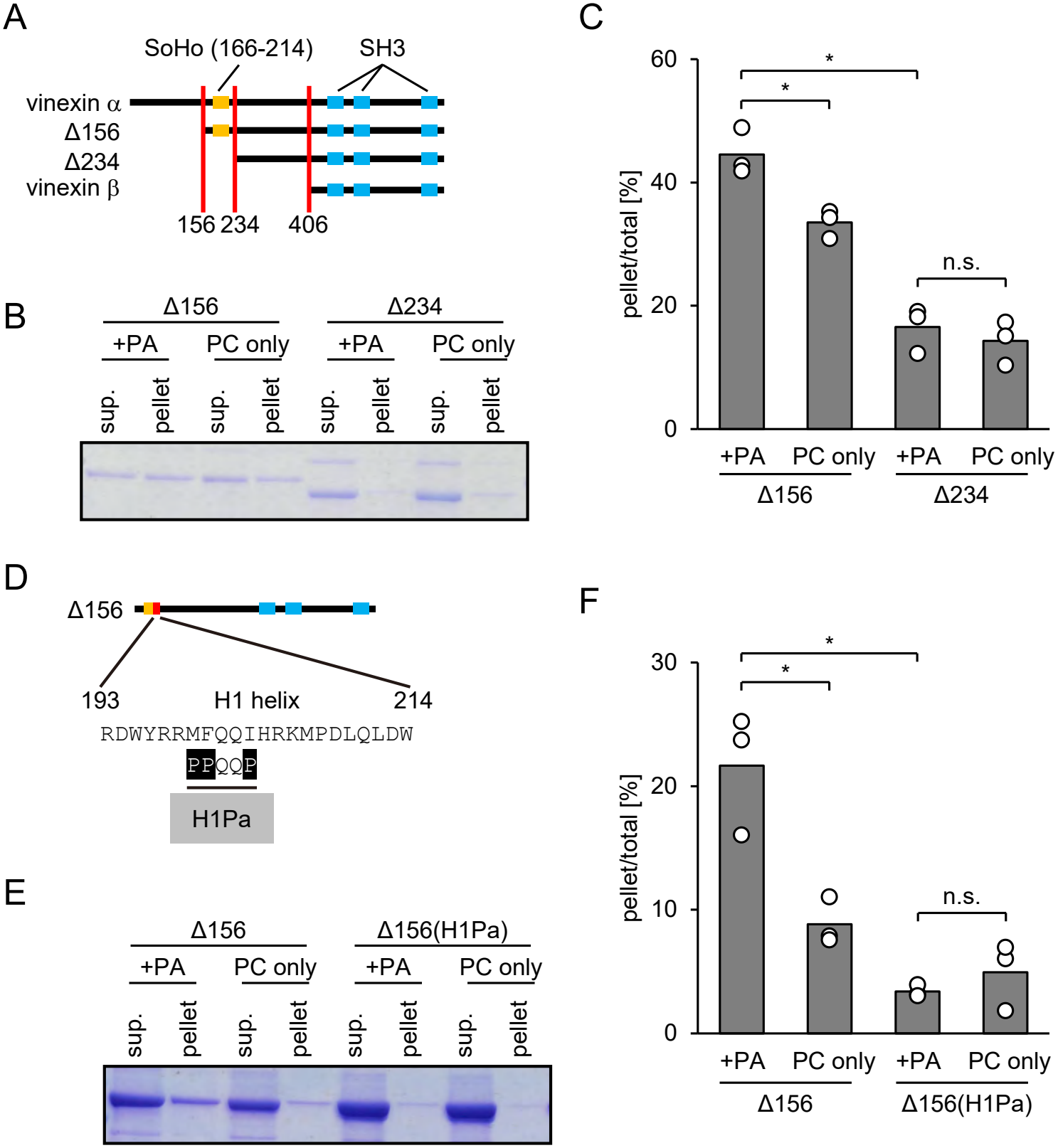
Amphiphilic H1 helix in SoHo domain is necessary to interact with PA. **(A)** Schematic diagram of the domain structure of full length vinexin α and N-terminal deleted mutants. **(B, C)** Liposome co-sedimentation assay of vinexin α Δ234. Vinexin α Δ234 purified from FreeStyle 293-F cells was incubated with PC liposome or 20 % (w/w) PA/PC liposome, followed by the ultracentrifugation. Lipid-binding abilities of vinexin α Δ234 were quantified as the ratio of protein in pellet fractions relative to total protein (C). **(D)** Sequences in H1 helix. **(E, F)** Liposome co-sedimentation assay of vinexin α Δ156(H1Pa). Vinexin α Δ156(H1Pa) purified from FreeStyle 293-F cells was analyzed as in (B, C). Data are representative of at least two independent experiments. The P-values were calculated with a Tukey’s post-hoc test. n.s., not significant, *, p<0.05.

Because vinexin α undergoes distinct modifications in *E. coli* compared to those in mammalian cells (Mitsushima et al., 2004; Umemoto et al., 2009), which might lead to different functional roles, we purified vinexin α Δ156 from mammalian cells (Supplementary Fig. S1B). As vinexin α interacts with vinculin (Kioka et al., 1999), we performed a visible immunoprecipitation (VIP) assay (Katoh et al., 2018) to examine whether the purified proteins retained their functions. Purified vinexin α Δ156 was co-precipitated with vinculin (Supplementary Fig. S1C), indicating that the purified protein has physiological function. We then performed a liposome co-sedimentation assay. As shown in Fig 1C and D, vinexin α Δ156 purified from mammalian cells was detected in the precipitates 1.8 times more with PA-containing liposomes than with PC liposomes (Fig. 1C, D). To investigate the specificity of vinexin α interaction with lipids, we compared PA-containing liposomes with liposomes that contained anionic lipids. Similar to the Membrane Lipid Strip assay using proteins purified from *E. coli*, vinexin α Δ156 co-precipitated with PA more than with other anionic lipids (Fig. 1E). Together, these observations suggest that vinexin α interacts specifically with PA.

Moreover, we examined whether PA is preferentially enriched in the plasma membrane at FAs. Using our previously established method (Tachibana et al., 2023), an FA-rich fraction was isolated and its lipid profile was analyzed using LC-MS/MS (Fig. 1F-H, Supplementary Fig. S1F). The lipid composition of FA-rich fractions exhibited a higher PA/PC ratio compared to total cellular membranes. Notably, the PA/PC ratio within the FA-rich fraction was comparable to the ratio of phosphatidylinositol (PI)/PC and phosphatidylinositol bisphosphate (PIP2)/PC. These results support the hypothesis that vinexin α interacts with PA at FAs.

### Amphipathic H1 helix in SoHo domain is necessary to interact with PA

While vinexin α is enriched in the lipid raft fraction, vinexin β is less enriched in this fraction (Nagasato et al., 2017). Furthermore, as shown above, vinexin β did not interact with PA, suggesting that the N-terminal region of vinexin α is important for PA binding. To investigate whether the SoHo domain located in N-terminal half is involved, we constructed another mutant, vinexin α Δ234, by deleting additional 78 residues from vinexin α Δ156, and subsequently conducted a liposome co-sedimentation assay (Fig. 2A-C). As shown in Figure 2B, the co-sedimentation of vinexin *α* Δ234 with PA-containing liposomes was significantly lower compared to that of vinexin *α* Δ156, indicating that the 157–234 aa region containing the SoHo domain is required for PA binding. Previous studies have shown that amphipathic helices mediate the interaction with PA (Kassas et al., 2017; Kwarteng et al., 2025; Nakanishi et al., 2004). Vinexin α has two predicted amphipathic helices named helix 1 (H1) and helix 2 (H2), the latter of which is known to interact with vinculin (Hino et al., 2019). Because the H1 helix is in the SoHo domain, we constructed a vinexin α Δ156(H1Pa) mutant (Fig. 2D), in which three residues were replaced with proline residues to impair the H1 helix but not to affect charged residues, and examined its PA-binding ability (Fig. 2E, F). H1Pa mutation impaired the co-sedimentation with PA-containing liposomes. These results suggest that the H1 amphipathic helix in the SoHo domain is involved in the interaction with PA.

### Vinexin α-PA interaction decreases vinexin α turnover in FAs

To examine whether vinexin α-PA interaction modulates vinexin α behavior at FAs, we established mouse embryonic fibroblasts (MEFs) stably expressing either exogenous mouse phospholipase D2 (mPLD2), which catalyzes the hydrolysis of PC to yield PA, or its inactive mutant, mPLD2(K758R) (Fig. 3A). To verify whether exogenous mPLD2 indeed promoted PA production, EGFP-PASS, a probe that specifically binds to PA (Zhang et al., 2014), was transiently expressed in these cells. To clearly distinguish plasma membrane-associated signals from the cytosolic background and quantify overall plasma membrane PA levels, cells were detached and rounded by brief trypsinization prior to live-cell imaging. More EGFP-PASS localized to the plasma membrane in mPLD2-expressing cells than in mPLD2(K758R)-expressing MEFs (Fig. 3B), indicating a high PA content in the plasma membrane of mPLD2-expressing cells (hereafter referred to as “PA-high” cells) and a low PA content in mPLD2(K758R)-expressing cells (referred as to “PA-low” cells). Using these cells, we next performed fluorescence recovery after photobleaching (FRAP) analysis of vinexin α in FAs to evaluate the effect of PA interaction on the residency of vinexin α at FAs. Full-length (FL) vinexin α recovered slowly and exhibited a larger immobile fraction calculated by curve-fitting of the recovery curves in PA-high cells compared to PA-low cells (Fig. 3C-E, Supplementary movies 1 and 2), suggesting a role of PA in stabilizing vinexin α localization at FAs.

**Figure 3.**
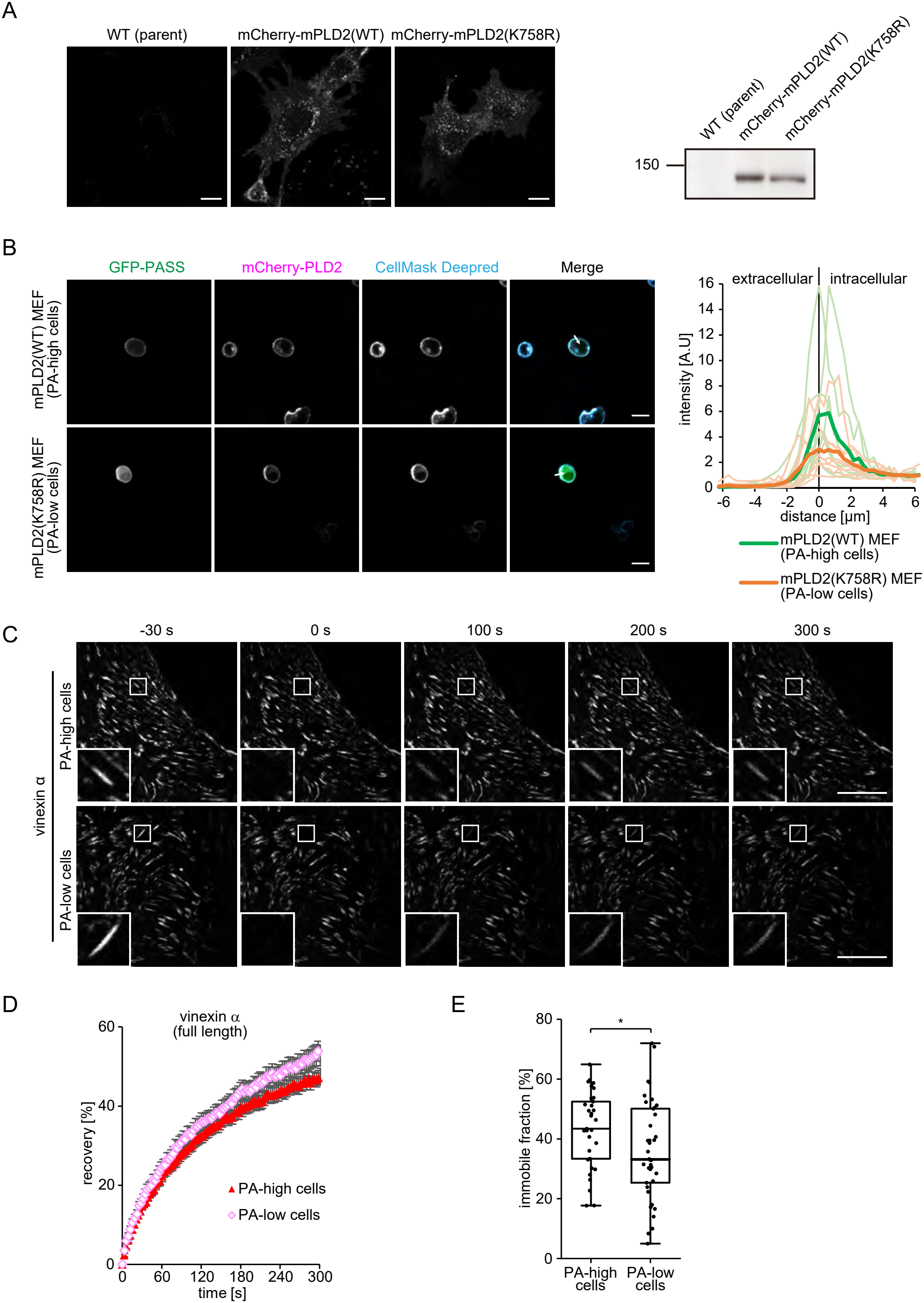
Vinexin α-PA interaction decreases vinexin α turnover in FAs. **(A)** The expression of mCherry-mPLD2(WT) or -mPLD2(K758R) were confirmed by fluorescence imaging and western blotting. Representative images of WT MEFs, mCherry-mPLD2(WT) MEFs and mCherry-mPLD2(K758R) MEFs (left panels). Protein lysates isolated from WT MEFs, mCherry-mPLD2(WT) MEFs and mCherry-mPLD2(K758R) MEFs were subjected to western blotting for antibody against mCherry (right panel). **(B)** PA production by PLD2 was confirmed by fluorescence image. EGFP-PASS was transiently expressed in MEFs stably expressing mCherry-mPLD2(WT) or -mPLD2(K758R). Cells were stained with plasma membrane marker (CellMask Deepred) and treated with trypsin for cell suspension. Line profiles were generated along a 12 µm segment in the direction of the white arrow from eight cells in each group. Light colors represent individual cells, while dark colors indicate the mean profile. 0 µm indicates the position of plasma membrane. **(C-E)** The turnover of vinexin α was evaluated by FRAP analysis. PA-high or PA-low cells were transfected with EGFP-vinexin α (full length), then seeded on FN-coated dishes. EGFP-positive FAs were photobleached and fluorescence recovery were analyzed. The areas inside the white insets were enlarged images (C). Normalized fluorescence recovery and immobile fraction of EGFP-FL vinexin α (D, E) were shown. *n*=33 (PA-high cells), *n*=38 (PA-low cells). Data are representative of two independent experiments. The P-values were calculated with Mann–Whitney U-tests. *, p<0.05. Scale bars: 20 µm.

To determine if this stabilization requires the PA-interaction region, FRAP analysis using vinexin α Δ156 and Δ234 was performed. Similar to FL vinexin α, vinexin α Δ156 recovered slowly and displayed an increased immobile fraction in PA-high cells compared to PA-low cells. In contrast, vinexin α Δ234 displayed faster recovery kinetics and a reduced immobile fraction relative to vinexin α Δ156 (Fig. 4A-D, Supplementary movies 3-6). Notably, the immobile fraction of vinexin α Δ234 showed no significant difference between PA-high and PA-low cells. Furthermore, we also investigated the effect of H1Pa mutation on the residency of vinexin α. Both the fluorescence recovery kinetics and immobile fraction of vinexin αΔ156(H1Pa) were comparable between PA-high and PA-low cells (Fig. 4E, F, Supplementary Fig. S2A, and Supplementary movies 7, 8). Taken together, these observations suggest that PA-binding through the H1 helix in the SoHo domain stabilizes the residency of vinexin α at FAs, thereby increasing the immobile fraction.

**Figure 4.**
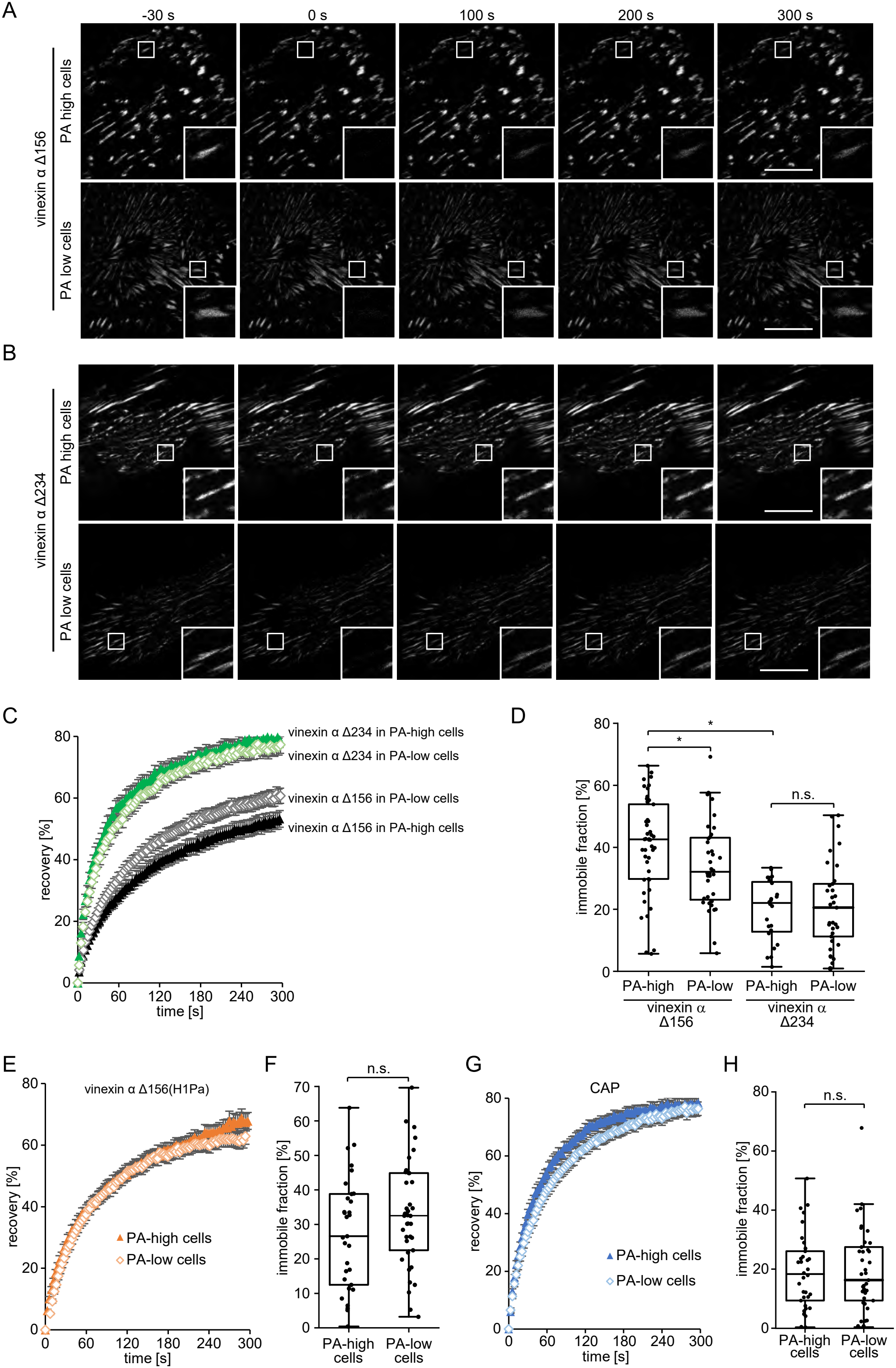
PA binding ability is necessary to regulate vinexin α turnover in FAs. **(A-F)** The turnover of vinexin α mutants with or without PA-binding ability was evaluated by FRAP analysis. PA-high or PA-low cells were transfected with EGFP-vinexin α Δ156 (A, C, D), or EGFP-vinexin α Δ234 (B, C, D), EGFP-vinexin α Δ156(H1Pa) (E, F), then seeded on FN-coated dishes. EGFP-positive FAs were photobleached and fluorescence recovery were analyzed. Normalized fluorescence recovery (C, E) and immobile fraction (D, F) were shown. **(G, H)** The turnover of CAP was evaluated by FRAP analysis as described in A-D. *n*=46 (vinexin α Δ156 in PA-high cells), *n*=36 (vinexin α Δ156 in PA-low cells). *n*=24 (vinexin α Δ234 in PA-high cells), *n*=33 (vinexin α Δ234 in PA-low cells). *n*=31 (vinexin α Δ156(H1Pa) in PA-high cells), *n*=38 (vinexin α Δ156(H1Pa) in PA-low cells). *n*=34 (CAP in PA-high cells), *n*=39 (CAP in PA-low cells). Data are representative of at least two independent experiments. The P-values were calculated with Mann–Whitney U-tests. n.s., not significant. Scale bars: 20 µm.

c-Cbl-associated protein (CAP, also known as SORBS1), another SORBS family protein that, like vinexin *α*, promotes the conformational change of vinculin on rigid ECMs (Ichikawa et al., 2017; Kuroda et al., 2018). Interestingly, residency of CAP at FAs were comparable between PA-high and PA-low cells (Fig. 4G, H, Supplementary Fig. S2B, and Supplementary movies 9, 10), suggesting a specific regulatory role of PA in the dynamics of vinexin α.

### Vinexin α - PA interaction promotes YAP/TAZ localization to nuclei

Lipid interactions regulate the functions of various proteins, including the FA proteins vinculin and talin (Huttelmaier et al., 1998; Saltel et al., 2009). Therefore, we hypothesized that vinexin α-PA interaction modulates vinexin α function. Both vinexin α and PA promote the nuclear localization of transcriptional coactivators, Yes-associated protein (YAP) and transcriptional coactivator with a PDZ-binding motif (TAZ) (Kuroda et al., 2018; Yu et al., 2012). To examine whether the vinexin α-PA interaction modulates YAP/TAZ translocation on rigid substrates, vinexin α- or vinexin α(H1Pa)-expressing cells were established from vinexin α-knockout MEFs and cultured on glass cover slips (Fig. 5A). Consistent with previous reports (Hino et al., 2019; Kuroda et al., 2018), the expression of wild-type vinexin α promoted the nuclear localization of YAP/TAZ, whereas vinexin α(H1Pa) mutant failed to do so (Fig. 5B, C). To test whether this enhancement of YAP/TAZ nuclear localization requires PA, cells were treated with FIPI, a PLD inhibitor. The suppression of PA levels by FIPI treatment was confirmed using EGFP-PASS staining of PA-high cells (Supplementary Fig. S3). Notably, FIPI treatment abolished the vinexin α-induced increase in YAP/TAZ nuclear localization. These observations suggest that the vinexin α-PA interaction is essential for vinexin α-mediated YAP/TAZ nuclear localization.

**Figure 5.**
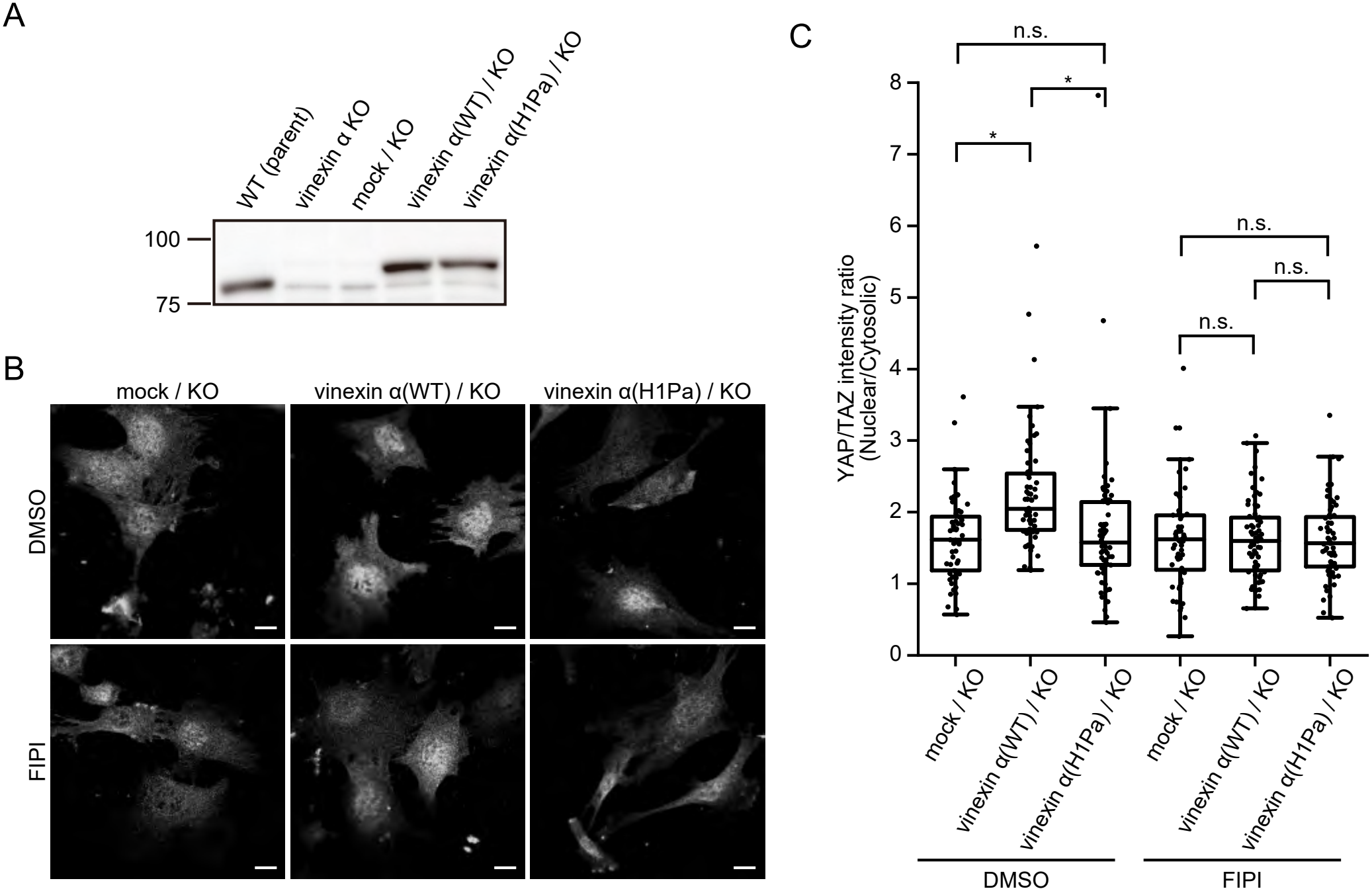
Vinexin α-PA interaction promotes YAP/TAZ localization to nuclei. **(A)** The expression of vinexin α and vinexin α(H1Pa) were confirmed by western blotting. Protein lysates from WT MEFs, vinexin knock out (KO) MEFs, mock/vinexin KO MEFs, vinexin α/vinexin KO MEFs and vinexin α(H1Pa)/vinexin KO MEFs were subjected to western blotting using anti-vinexin α antibody. **(B, C)** YAP/TAZ translocation into nuclei was evaluated by immunostaining. Mock/vinexin KO MEFs, vinexin α/vinexin KO MEFs and vinexin α(H1Pa)/vinexin KO MEFs were treated with or without 1 μM FIPI for 4 h and then immunostained with anti-YAP/TAZ antibody. Representative images were shown. The ratio of nucleus/cytosol was shown in (C). *n*=55 (mock/vinexin KO; DMSO), *n*=62 (vinexin α/vinexin KO; DMSO), *n*=68 (vinexin α(H1Pa)/vinexin KO; DMSO), *n*=56 (mock/vinexin KO; FIPI), *n*=68 (vinexin α/vinexin KO; FIPI), *n*=61 (vinexin α(H1Pa)/vinexin KO; FIPI). The P-values were calculated with Mann–Whitney U-tests. n.s., not significant. Scale bars: 20 µm.

Finally, because PA-dependent YAP/TAZ localization is regulated by the Hippo pathway (Han et al., 2018), we investigated whether YAP and LATS1 phosphorylation is regulated by vinexin α-PA interaction (Supplementary Fig. S3B). Immunoblotting analysis showed that neither vinexin α expression nor the FIPI treatment modulated YAP or LATS1 phosphorylation. These results suggest that the YAP/TAZ nuclear localization enhanced by vinexin α-PA interaction is independent of the Hippo pathway.

## Discussion

Although the plasma membrane at FAs is characterized as a distinct lipid composition (Tachibana et al., 2023), the physiological significance of individual membrane lipids remains poorly understood. In this study, we demonstrated that the FA-localized protein vinexin α specifically interacts with PA, but not PG, PS or PI(4,5)P_2_ using lipid strip and liposome co-sedimentation assay. PA stabilizes the residency of vinexin α at FAs, thereby increasing its immobile fraction in a manner dependent on the PA-vinexin α interaction. Furthermore, vinexin α-PA interaction is indispensable for vinexin α-mediated promotion of YAP/TAZ nuclear localization. Taken together, our findings reveal a novel role of PA within FA membrane lipids in regulating both the dynamics and function of FA-associated proteins.

Vinexin α requires the 157-234 aa region for its interaction with PA. This region encompasses the SoHo domain, a phylogenetically conserved region whose precise functions have remained elusive (Kioka et al., 2002). A key structural characteristic of this domain is the presence of an amphipathic helix containing multiple positively charged residues. In the case of vinexin α, the H1 amphipathic helix within SoHo domain harbors five positively charged residues (4 arginine and 1 lysine) (Fig. 2D). Notably, disruption of this H1 helix impairs its interaction with PA. This is consistent with previous reports demonstrating that PA interactions with proteins are frequently mediated by amphipathic helices, particularly those enriched with positively charged amino acids (Hofbauer et al., 2018; Nakanishi et al., 2004). These results demonstrate a critical role for the H1 helix in the SoHo domain in mediating the PA interaction.

Although PA constitutes less than a few percent of the total lipids in the plasma membrane (Lorent et al., 2020), it plays a critical role in the formation of various adhesion structures, including podosomes, and regulates leukocyte adhesion (Bolomini-Vittori et al., 2019; Speranza et al., 2014). Concurrently, PA-producing enzymes, such as PLDs and diacylglycerol kinases, have been shown to modulate cellular adhesion and migration (Chianale et al., 2007; Iyer et al., 2006; Shiozaki et al., 2015). Furthermore, PA regulates integrin activity and cell spreading by recruiting small GTPase Rac to FAs (Chae et al., 2008). In this study, we demonstrated that the plasma membrane in FAs contains a higher concentration of PA compared to total cellular membrane, and that vinexin α directly interacts with this lipid. Interestingly, protein-PA interactions mediated by amphipathic helices are enhanced in the presence of cholesterol (Kwarteng et al., 2025). Considering our previous finding that the plasma membrane in FAs is enriched in cholesterol (Tachibana et al., 2023), vinexin α may preferentially interact with PA in FAs through the synergistic effects of PA and cholesterol. Because vinexin α promotes cell migration in an ECM stiffness-dependent manner (Yamashita et al., 2014), these findings strongly suggest that the interaction of vinexin α with PA mediates PA-dependent regulation of cellular behaviors, including cell migration.

PA contributes to the enhanced nuclear translocation of YAP/TAZ mediated by vinexin α. One possible mechanism is that PA retains vinexin α in the vicinity of the plasma membrane, thereby facilitating its interaction with vinculin. Previous studies have shown that protein interactions can be facilitated by translocation to the membrane (Huang et al., 2024; Yogurtcu and Johnson, 2018). Similarly, interactions between FA proteins and membrane lipids may help the assembly of protein complexes at FAs (Huttelmaier et al., 1998; Saltel et al., 2009). In our previous study, we demonstrated that the interaction between vinexin α and vinculin induces conformational changes in vinculin and promotes YAP/TAZ nuclear translocation in cells cultured on rigid ECM (Hino et al., 2019; Kuroda et al., 2018; Yamashita et al., 2014). Thus, PA may facilitate the interaction between vinexin α and vinculin, thereby promoting the conformational activation of vinculin and ultimately enhancing the nuclear translocation of YAP/TAZ. Because our cellular assays were performed on rigid glass substrates, it remains an important question for future studies whether ECM stiffness directly modulates local PA levels or PLD activity at FAs.

In conclusion, this study expands our understanding of functions of membrane lipids at FA as active regulators of dynamics and functions of FA-associated proteins. By identifying the H1 amphipathic helix within the SoHo domain as the critical structural determinant for vinexin α-PA interaction, we provide a molecular basis for how vinexin α is stably retained at FAs. Crucially, the PA interaction not only regulates the residency of vinexin α but also governs downstream mechanosensitive signaling, including the nuclear translocation of YAP/TAZ. Given the pivotal role of ECM stiffness sensing and YAP/TAZ nuclear localization in stem cell differentiation and cancer progression, our findings unveil a previously unappreciated regulatory layer where specific membrane lipids actively modulate protein dynamics to dictate cell fate.

## Materials and Methods

### Plasmid construction

pColdI-ΔHis-GST-vinexin α Δ156, pColdI-ΔHis-GST-vinexin β, pCDH-EF1-GST-GFP-SGX3-IRES-Blast, pCDH-EF1-GST-GFP-SGX3-vinexin α-IRES-Blast, and pCDH-EF1-GST-GFP-SGX3-vinexin α Δ156-IRES-Blast were previously reported (Ichikawa et al., 2017; Yamashita et al., 2014). Vinexin α Δ234, which lacks 1-234 a.a., and vinexin α Δ156(H1Pa) were generated using an In-Fusion® HD cloning kit (Clontech, Mountain View, CA) and subcloned into pCDH-EF1-GST-GFP-SGX3-IRES-Blast. The pGEX-GFP-nanobody was kindly provided by Dr. Yohei Katoh (Kyoto University, Japan). mPLD2 and mPLD2(K758R) (Watanabe et al., 2004) (both kindly provided by Dr. Yasunori Kanaho (Tsukuba University, Japan)) were subcloned into the pCDH-EF1-mCherry-SGX3-IRES-Hygro vector. pCDH-mEGFP-PASS (Zhang et al., 2014) was kindly provided by Dr. Guangwei Du (Texas University, USA).

### Antibodies and reagents

1,2-dioleooyl-sn-glycero-3-phosphocholine (#850375C), L-α-phosphatidic acid (egg, chicken-monosodium salt) (#840101C), 1,2-dioleoyl-sn-glycero-3-phospho-L-serine (sodium salt) (#840035C), 1-palmitoyl-2-oleoyl-*sn*-glycero-3-phospho-(1′-*rac*-glycerol) (sodium salt) (#840475C), and L-α-phosphatidylinositol-4,5-bisphosphate (brain porcinetriammonium salt) (#840046X) were purchased from Avanti Polar Lipids (Alabaster, AL, USA). Mouse monoclonal anti-YAP antibody (sc-101199, 1:1000 for western blotting (WB)/1:100 for immunostaining) was purchased from Santa Cruz Biotechnology, Inc. (Santa Cruz, CA, USA). Rabbit monoclonal anti-LATS1 (#3477, 1:1000 for WB), rabbit polyclonal anti-p-YAP(S127) (#4911, 1:1000 for WB), and anti-p-LATS1(S909) (#9157, 1:1000 for WB) antibodies were purchased from Cell Signaling Technology (Danvers, MA, USA). Mouse monoclonal anti-mCherry antibody (#632543, 1:1000 for WB) was purchased from Clontech (Mountain View CA, USA). Alexa Fluor 633-conjugated goat anti-mouse IgG antibody and CellMask Deep Red were purchased from Thermo Fisher Scientific (Waltham, MA, USA).

### Cell culture

Freestyle 293-F cells (Thermo Fisher Scientific) were cultured in 293 expression medium (Thermo Fisher Scientific) at 37°C in a humidified atmosphere of 8% CO_2_ on an orbital shaker rotating at 120 rpm. Wild-type (WT) MEFs and vinexin α knockout (KO) MEFs were established as described previously (Kioka et al., 2010; Yamashita et al., 2014). To establish mCherry-mPLD2 or -mPLD2(K758R)-expressing MEFs, WT MEFs were transfected with the target plasmid using Lipofectamine LTX and PLUS Reagent (Life Technologies), followed by incubation in selection medium containing 500 µg/mL Hygromycin B. Lentiviruses for vinexin α or its H1Pa mutant expression were generated as described using lentiviral third-generation vectors (pCDH, pMD2.G (#12259), pRSV-Rev (#12253), and pMDLg/pRRE (#12251)) (Addgene, Cambridge, MA, USA). Vinexin α KO MEFs were incubated with lentivirus, followed by incubation in a selection medium containing 3 µg/mL Blasticidin S. WT MEFs, mCherry-mPLD2-expressing MEFs, mCherry-mPLD2(K758R)-expressing MEFs, vinexin α KO MEFs, vinexin α/vinexin α KO MEFs, vinexin α(H1Pa)/vinexin α KO MEFs, mock/vinexin α KO MEFs, and HEK293 cells were cultured in Dulbecco’s modified Eagle’s medium (Nacalai Tesque, Kyoto, Japan) supplemented with 10% fetal bovine serum (Gibco/Thermo Fisher Scientific) at 37°C in a humidified atmosphere of 5% CO_2_. PLD2 was inhibited by incubating cells with 1 µM FIPI (#528245, Merck, Darmstadt, Germany)/DMSO in medium for 4 h at 37°C.

### Purification of vinexin α mutants from E. coli

Purification of vinexin α Δ156 and vinexin β was performed as described previously (Ichikawa et al., 2017; Yamashita et al., 2014) with slight modifications. Briefly, GST-vinexins were transiently expressed in *E. Coli* Rosetta^TM^ (DE3) strain (Novagen/Merck Millipore). For purification, the cells were suspended in purification buffer (50 mM Tris-HCl (pH 8.0 at 4°C), 500 mM NaCl, 10% (v/v) glycerol) 27 mL, and 1% cOmplete protease inhibitor cocktail (Roche, Basel, Switzerland) was added, followed by 10% (w/v) 3-[(3-Cholamidopropyl) dimethylammonio] propanesulfonate (CHAPS) 3 mL. After centrifugation to remove the insoluble fraction, Glutathione Sepharose 4B (GE Healthcare, Chicago, IL, USA) was added, and proteins were eluted using 20 mM glutathione (Reduced Form) and 1 mM DTT/elution buffer (0.5% (w/v) CHAPS, 50 mM Tris-HCl (pH 9.0 at 4°C), 1 M NaCl, and 10% (v/v) glycerol). Purified proteins were subjected to lipid-binding or liposome co-sedimentation assays.

### Purification of vinexin α mutants from mammal cells

GST-EGFP-SGX3-vinexin α Δ156, Δ234, and Δ156(H1Pa) were transiently expressed in FreeStyle 293-F cells using Polyethyleneimine MAX (Polysciences, Warrington, PA, USA). For purification, the cells were solubilized with an equal volume of purification buffer (2% (w/v) CHAPS, 50 mM Tris-HCl (pH 7.5 at 4°C), 1 M NaCl, 10% (v/v) glycerol) and 1% cOmplete protease inhibitor cocktail. After centrifugation at 45,000 × *g* for 30 min to remove the insoluble fraction, Glutathione Sepharose 4B was added, and the mixture was incubated overnight at 4°C. Proteins were eluted using 20 mM glutathione (Reduced Form) and 1 mM DTT/elution buffer (0.5% (w/v) CHAPS, 50 mM Tris-HCl (pH 9.0 at 4°C), 1 M NaCl, and 10% (v/v) glycerol), and were cleaved using HRV 3C protease (Merck). Purified proteins were further purified by gel filtration using a Superdex^TM^ 200 Increase 10/300 GL column (GE Healthcare) equilibrated in the elution buffer. Peak fractions were concentrated for the liposome co-sedimentation assay.

### Western blotting

Whole-cell lysates were prepared in lysis buffer (1% SDS and 1% cOmplete protease inhibitor cocktail in PBS, with the addition of 1% phosphatase inhibitor cocktail 2 and 3 (Sigma-Aldrich) for phosphorylated proteins). Equal amounts of lysates were analyzed by SDS-PAGE and western blotting as described (Tachibana et al., 2023).

### Lipids binding assay

The buffer containing the purified proteins was replaced with TBS using a PD Spin Trap G-25 column (GE Healthcare). Purified proteins (0.01 µM) in 1% skim milk were mixed with Membrane Lipid Strips (P-6002, Echelon Biosciences, Salt Lake City, UT, USA) blocked with 1% skim milk/TBS at 4°C overnight. The membrane was subjected to western blotting using anti-GST antibody.

### Liposome co-sedimentation assay

Liposomes were prepared as described previously (Sakata et al., 2024), with some modifications. Briefly, dried lipids (PC alone or a mixture of PC and an acidic lipid (PA, PS, PG, or PI(4,5)P_2_) at a weight ratio of 4:1) were resuspended in liposome buffer (10 mM HEPES (pH 8.5), 300 mM NaCl, and 0.1 mM EDTA) at a final lipid concentration of 5 mg/mL. The suspension was sonicated using a Bioruptor (Cosmo Bio, Tokyo, Japan). The buffer containing purified proteins was replaced with liposome buffer (10 mM HEPES (pH 8.5 at 25°C), 300 mM NaCl, and 0.1 mM EDTA), which was required to prevent self-aggregation of purified vinexin α proteins, using PD Spin Trap G-25. Seven micrograms of purified proteins were mixed with 5 mg/mL liposomes at 15°C for 30 min, followed by ultracentrifugation at 100,000 × *g* for 15 min. The supernatant and pellet were subjected to SDS-PAGE, followed by CBB staining.

### VIP assay

pGEX-GFP-nanobody was transiently expressed in *E. Coli* DH5α (Toyobo, Osaka, Japan). For purification, cells were sonicated and treated with 1 % (v/v) TritonX-100. After centrifugation at 20,700 × *g* for 20 min to remove the insoluble fraction, Glutathione Sepharose 4B was added, and the mixture was incubated overnight at 4°C. GFP-nanobody was purified after washing with wash buffer (5 mM DTT, 0.1% TritonX-100 / PBS) and stored with 0.02% (w/v) sodium azide. mCherry-vinculin was transiently expressed in HEK293 cells. Cell lysates were mixed with purified GST-EGFP-SGX3-vinexin α Δ156 or EGFP-GST and incubated at 4°C for 1.5 h. After incubation, GFP-nanobody was added, and the mixture was resolved in PBS.

### Isolation of the FA-rich fraction

The FA-rich fraction was isolated as described previously (Tachibana et al., 2023). Briefly, WT MEFs were seeded (24 h, 6.0×10^5^ cells) on 10-cm dishes coated with 5 µg/mL fibronectin (Sigma-Aldrich) in PBS and blocked with 1% bovine serum albumin (BSA; Sigma-Aldrich, A7638) in PBS. Cells were treated with hypotonic buffer (2.5 mM triethanolamine, pH 7.0) for 1.5 min, and then the nucleus, cytosol, organelles, and most of the plasma membrane were removed using PBS in a Waterpik WJ6RW Interplak Dental Water Jet (Conair, Stamford, CT, USA) with a jet power of 300 mL/min. The plate surface was thoroughly washed for 2 min using a water jet. The intact and FA-rich fractions were scraped from the plates with TBS for lipid quantification.

### LC-MS/MS

All internal standard reagents for LC-MS/MS were purchased from Avanti polar lipids (Alabama, AL, USA). Methanol and isopropanol of LC/MS quality, and chloroform of JIS special grade were obtained from Kanto-chemical Co.,Inc. (Tokyo, Japan). Ultrapure water was obtained from a Milli-Q water system (Millipore, Milford, MA, USA).

Lipidome analysis was conducted according to the Lipidome lab Multiphospholipid Scan package (Lipidome lab, Akita, Japan), using liquid chromatography triple quadrupole mass spectrometry (LC-TQMS) based on the methods described previously (Kanemaru et al., 2022; Shindou et al., 2017). Briefly, the sample was dissolved with methanol, and then homogenized. Total lipids were extracted using the liquid-liquid extraction as Bligh & Dyer methods (Bligh and Dyer, 1959). In addition, to analyze acidic phospholipids (PLs) such as PA and PI, another aliquot of the same lipid extract was added with an equal volume of methanol before being loaded onto a diethylaminoethyl-cellulose column (Santa Cruz Biotechnology) pre-equilibrated with chloroform. After successive washes with chloroform/methanol (1:1, v/v), the acidic PLs were eluted with chloroform/methanol/HCl/water (12:12:1:1, v/v). The resultant fraction was subjected to a methylation reaction with TMS-diazomethane, followed by evaporation to dryness to give a residue, which was re-dissolved in methanol.

Liquid chromatography (LC)-electrospray ionization-MS/MS analysis was performed using the Xevo TQ-XS mass spectrometer with an ACQUITY UPLC H-Class (Waters). The lipids were separated on a Waters X-Bridge C18 column (3.5 μm, 150 mm × 1.0 mm internal diameter) at 40 °C using a gradient solvent system as follows: mobile phase A was isopropanol/methanol/water (5/1/4 v/v/v) supplemented with 5 mM ammonium formate and 0.05% ammonium hydroxide (28% in water); mobile phase B was isopropanol supplemented with 5 mM ammonium formate and 0.05% ammonium hydroxide (28% in water) with flow rate was 80 μL/min. Lipid species were measured using multiple reaction monitoring (MRM) in positive ion mode. Peak areas of individual species were normalized with those of the internal/surrogate standards (15:0/18:1-d7 PC, 15:0/18:1-d7 PA, 15:0/18:1-d7 PI and 17:0/20:4 PIP_2_), which were added to the samples before lipid extraction. The LC-MS/MS raw data were processed using analytical software (MassLynx4.2; Waters). The quantification and annotation method used in this study corresponds to “absolute quantification Level 2” and “ Fatty Acyl/Alkyl Level ” defined by the Lipidomics Standard initiative, respectively (Lipidomics Standards Initiative, 2019).

### PA-probe analysis

Cells transiently expressing EGFP-PASS were stained with membrane markers (1:12,500 diluted CellMask Deep Red in PBS) for 5 min at 37°C. After staining, the cells were suspended in 0.05% (w/v) trypsin/PBS for 2 min at 37°C, followed by live imaging.

### FRAP analysis

FRAP was performed as previously (Ichikawa et al., 2017) described, with slight modifications. Briefly, cells expressing GFP-fused proteins were cultured for 24 h on fibronectin (5 µg/mL)-coated 35 mm glass-bottomed dishes and imaged at 37°C in an atmosphere containing 5% CO_2_ in FluoroBrite DMEM (Thermo Fisher Scientific) supplemented with 10% FBS, sodium pyruvate, and GlutaMAX (Thermo Fisher Scientific). FRAP experiments were conducted using an LSM700 microscope with a Plan-Apochromat 100x/1.4 NA oil immersion objective lens (Carl Zeiss AG, Oberkochen, Germany). Five FAs in each cell were selected, and each whole FA was manually encircled as a region of interest (ROI) and photobleached. Images were acquired every 3 s from three frames before photobleaching to 100 frames after photobleaching and analyzed using ZEN 2009 software (Carl Zeiss AG). The photobleached ROI was normalized to the non-photobleached FAs in each cell. Each FRAP curve was fitted to a single exponential function, followed by the calculation of the immobile fraction using Excel.

### Immunofluorescence staining and confocal microscopy

Cells were fixed with 2% (w/v) paraformaldehyde in PBS and permeabilized with 0.2% TritonX-100 in PBS. The samples were blocked with 10% goat serum in phosphate-buffered saline (PBS). The samples were then immunostained by incubating the cells with primary antibodies for 1 h at room temperature (RT) and secondary antibodies for 1 h at RT. The Nuclei were stained using 1:2000 diluted Hoechst (Dojindo, Kumamoto, Japan) in 10% goat serum in PBS for 1 h at RT. The mean intensity of YAP/TAZ in the nuclei and cytosol was analyzed using ImageJ, followed by the calculation of the nucleus-to-cytosol intensity ratio as described (Hino et al., 2019).

### Statistical analysis

Data are presented as the mean ± s.e.m.. Statistical significance was calculated by one-way analysis of variance using Tukey’s multiple comparison test when comparing normally distributed multiple groups or the Mann-Whitney U-test after Kruskal-Wallis ANOVA when comparing not normally distributed multiple groups. Statistical analyses were performed using the OriginPro software.

## Acknowledgments

We thank Dr. Yohei Katoh (Kyoto University, Japan) for providing the GFP-nanobody plasmid, Dr. Yasunori Kanaho (Tsukuba University, Japan) for the mPLD2 and mPLD2(K758R) plasmids, Dr. Guangwei Du (Texas University, USA) for the mEGFP-PASS plasmid, and Dr. Toshiaki Sakisaka (Kobe University) for the GST-PH(RA-RhoGAP) (Kurooka et al., 2011) plasmid.

## Competing interests

The authors declare no competing or financial conflicts of interest.

## Author contributions

Conceptualization: N. K; Formal analysis: H.T., Y.I., K.K., N. K; Investigation: H.T., Y.I., K.K., H.N., K.U., Y.K.; Data curation: H.T., Y.I., K.K., H.N., N. K; Writing – original draft: H.T., N. K; Supervision: N. K; Funding acquisition: N. K.

## Funding

This work is supported by JSPS-KAKENHI (19K22279, 21H04713, 25K01978, 26K22939 to N.K.) and the Japan Agency for Medical Research and Development, the Advanced Research and Development Programs for Medical Innovation (N.K).

---

**Supplementary Figure S1.**
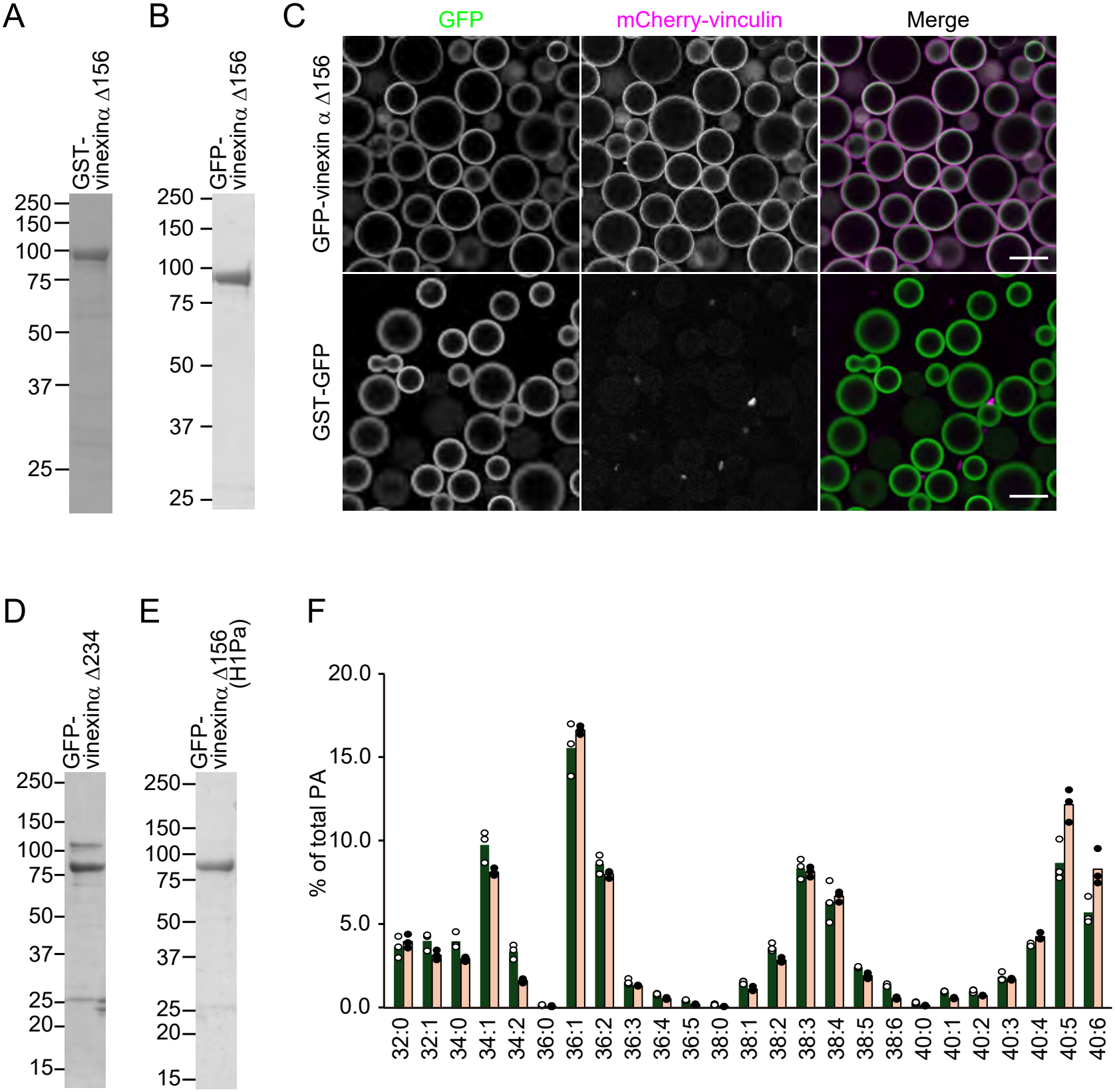
(A, B) CBB staining of GST-vinexin α Δ156 purified from *E. coli* (A) and FreeStyle 293-F cells (B). (C) Interaction between purified EGFP-vinexin α Δ156 or GST-EGFP and mCherry-vinculin, as analyzed by VIP assay. Scale bars: 100 µm. (D, E) CBB staining of vinexin α Δ234 (D), and vinexin α Δ156(H1Pa) (E) purified from FreeStyle 293-F cells. (F) Related to Fig. 1F, quantitative comparison of PA species with variable acyl chain composition is shown. PA molecules are denoted as X:Y, where X represents the total number of acyl chain carbons and Y represents the total number of double bonds.

**Supplementary Figure S2.**
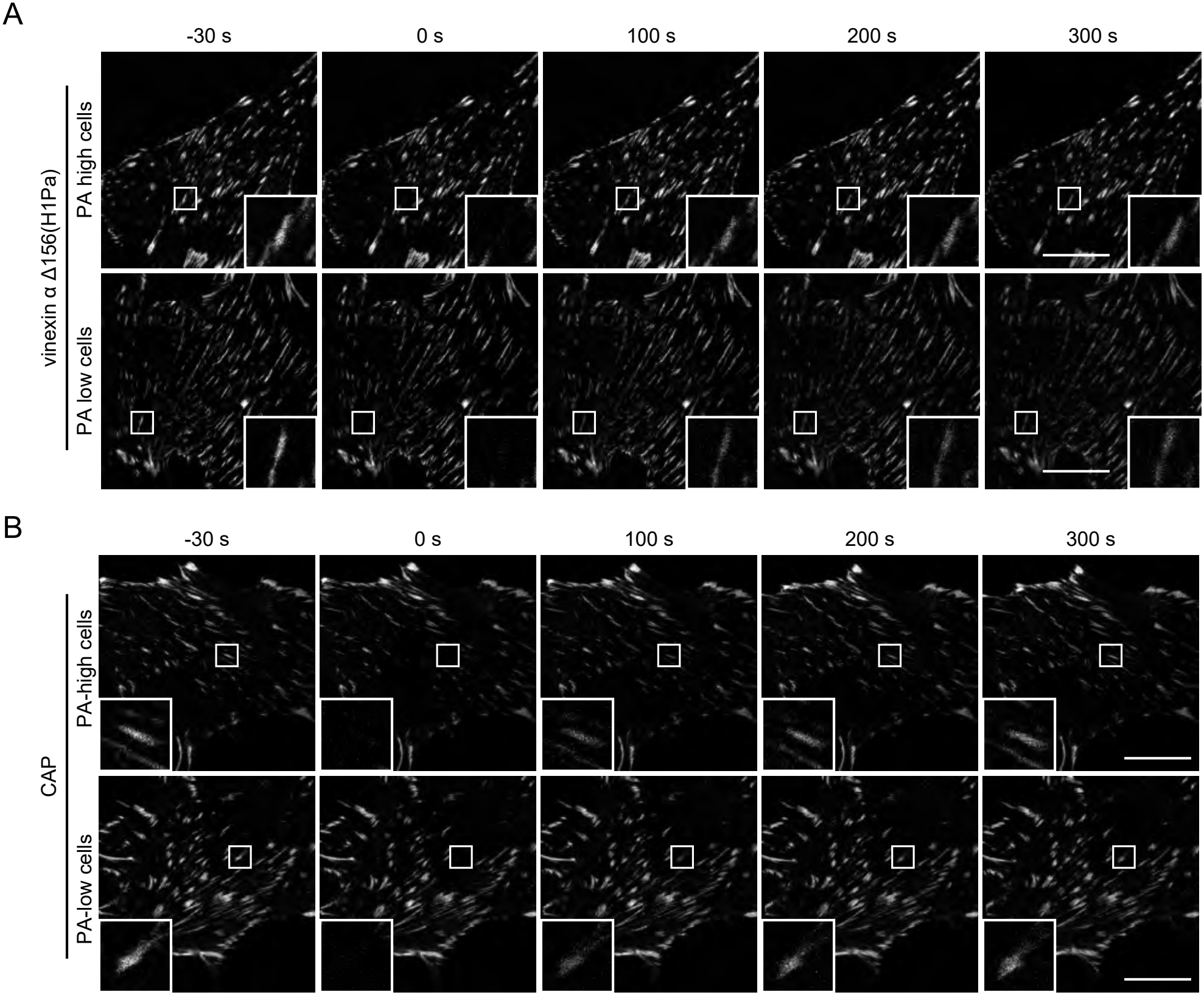
Related to Fig. 4, representative image of EGFP-vinexin α Δ156(H1Pa) (A) or EGFP-CAP (B) in PA-high or PA-low cells. The areas inside the white insets were enlarged images.

**Supplementary Figure S3.**
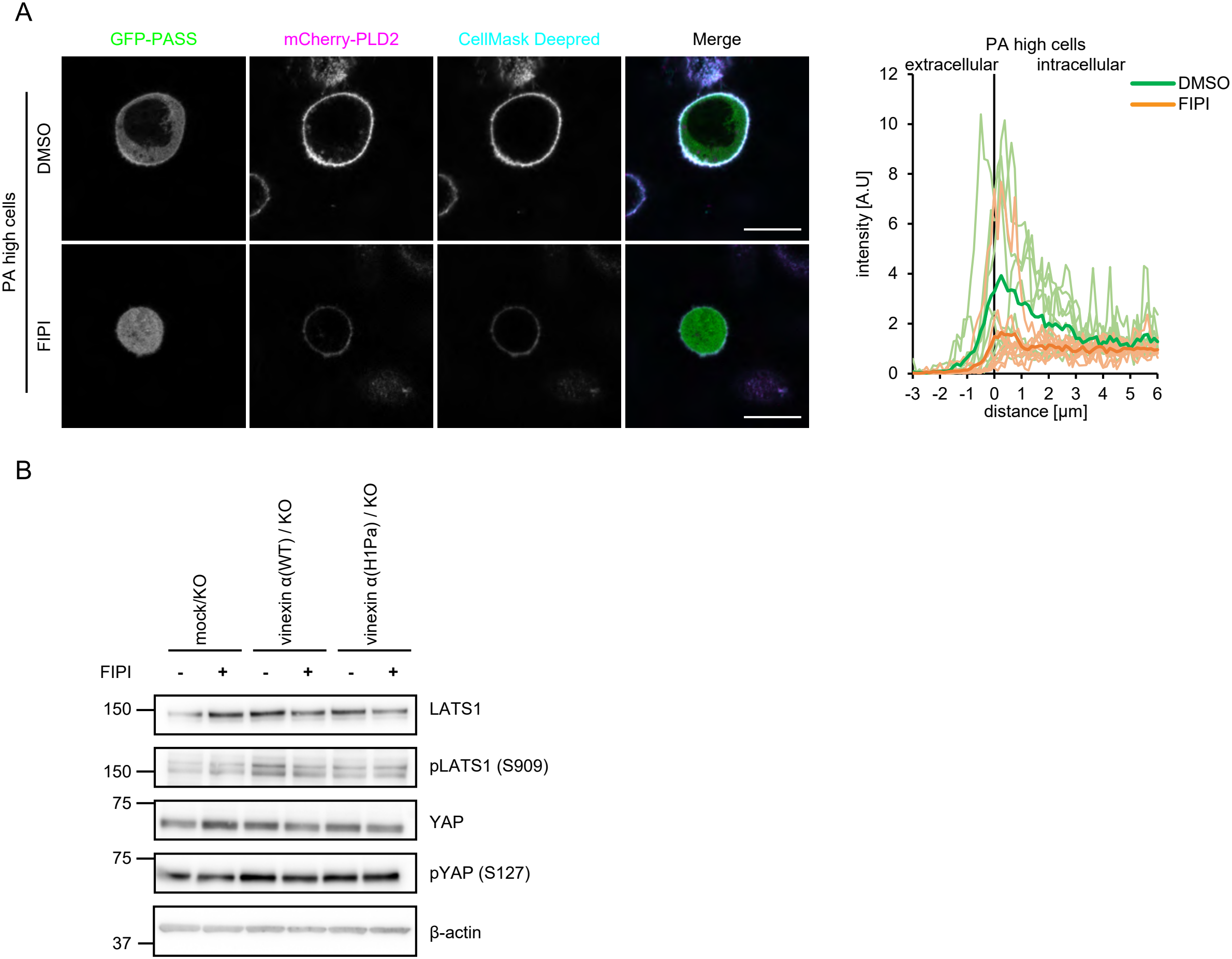
(A) Related to Fig. 5, the effect of FIPI treatment on the PA accumulation on the plasma membrane was evaluated. EGFP-PASS was transiently expressed in PA-high cells then treated with or without 1 μM FIPI for 4 h. Cells were stained with plasma membrane marker (CellMask Deepred) and treated with trypsin for cell suspension. Line profiles were generated along a 12 µm segment in the direction of the white arrow from ten cells in each group. Light colors represent individual cells, while dark colors indicate the mean profile. 0 µm indicates the position of plasma membrane. (B) YAP and LATS1 phosphorylation were evaluated by western blotting. Protein lysates from mock/vinexin knock out (KO) MEFs, vinexin α/vinexin KO MEFs and vinexin α(H1Pa)/vinexin KO MEFs were subjected to western blotting using indicated antibodies.

## Supplementary Movies

**Supplementary movie 1**

FRAP analysis of full length vinexin α in PA-high cell

**Supplementary movie 2**

FRAP analysis of full length vinexin α in PA-low cell

**Supplementary movie 3**

FRAP analysis of vinexin α Δ156 in PA-high cell

**Supplementary movie 4**

FRAP analysis of vinexin α Δ156 in PA-low cell

**Supplementary movie 5**

FRAP analysis of vinexin α Δ234 in PA-high cell

**Supplementary movie 6**

FRAP analysis of vinexin α Δ234 in PA-low cell

**Supplementary movie 7**

FRAP analysis of vinexin α Δ156H1Pa in PA-high cell

**Supplementary movie 8**

FRAP analysis of vinexin α Δ156H1Pa in PA-low cell

**Supplementary movie 9**

FRAP analysis of CAP in PA-high cell

**Supplementary movie 10**

FRAP analysis of CAP in PA-low cell

## Notes

### Competing Interest Statement

The authors have declared no competing interest.

## References

Bligh, E. G. and Dyer, W. J. (1959). A rapid method of total lipid extraction and purification. Can J Biochem Physiol 37, 911–7.

Bolomini-Vittori, M., Mennens, S. F. B., Joosten, B., Fransen, J., Du, G., van den Dries, K. and Cambi, A. (2019). PLD-dependent phosphatidic acid microdomains are signaling platforms for podosome formation. Sci Rep 9, 3556.

Burridge, K. and Feramisco, J. R. (1980). Microinjection and localization of a 130K protein in living fibroblasts: a relationship to actin and fibronectin. Cell 19, 587–95.

Chae, Y. C., Kim, J. H., Kim, K. L., Kim, H. W., Lee, H. Y., Heo, W. D., Meyer, T., Suh, P. G. and Ryu, S. H. (2008). Phospholipase D activity regulates integrin-mediated cell spreading and migration by inducing GTP-Rac translocation to the plasma membrane. Mol Biol Cell 19, 3111–23.

Chianale, F., Cutrupi, S., Rainero, E., Baldanzi, G., Porporato, P. E., Traini, S., Filigheddu, N., Gnocchi, V. F., Santoro, M. M., Parolini, O. et al. (2007). Diacylglycerol kinase-alpha mediates hepatocyte growth factor-induced epithelial cell scatter by regulating Rac activation and membrane ruffling. Mol Biol Cell 18, 4859–71.

Ciobanasu, C., Faivre, B. and Le Clainche, C. (2014). Actomyosin-dependent formation of the mechanosensitive talin-vinculin complex reinforces actin anchoring. Nat Commun 5, 3095.

del Rio, A., Perez-Jimenez, R., Liu, R., Roca-Cusachs, P., Fernandez, J. M. and Sheetz, M. P. (2009). Stretching single talin rod molecules activates vinculin binding. Science 323, 638–41.

Di Paolo, G., Pellegrini, L., Letinic, K., Cestra, G., Zoncu, R., Voronov, S., Chang, S., Guo, J., Wenk, M. R. and De Camilli, P. (2002). Recruitment and regulation of phosphatidylinositol phosphate kinase type 1 gamma by the FERM domain of talin. Nature 420, 85–9.

Engler, A. J., Sen, S., Sweeney, H. L. and Discher, D. E. (2006). Matrix elasticity directs stem cell lineage specification. Cell 126, 677–89.

Gaus, K., Le Lay, S., Balasubramanian, N. and Schwartz, M. A. (2006). Integrin-mediated adhesion regulates membrane order. The Journal of cell biology 174, 725–34.

Geiger, B. (1982). Restricted mobility of membrane constituents in cell-substrate focal contacts of chicken fibroblasts. The Journal of Cell Biology 93, 495–500.

Han, H., Qi, R., Zhou, J. J., Ta, A. P., Yang, B., Nakaoka, H. J., Seo, G., Guan, K. L., Luo, R. and Wang, W. (2018). Regulation of the Hippo Pathway by Phosphatidic Acid-Mediated Lipid-Protein Interaction. Mol Cell 72, 328–340 e8.

Hemmings, L., Rees, D. J., Ohanian, V., Bolton, S. J., Gilmore, A. P., Patel, B., Priddle, H., Trevithick, J. E., Hynes, R. O. and Critchley, D. R. (1996). Talin contains three actin-binding sites each of which is adjacent to a vinculin-binding site. J Cell Sci 109 ( Pt 11), 2715–26.

Hino, N., Ichikawa, T., Kimura, Y., Matsuda, M., Ueda, K. and Kioka, N. (2019). An amphipathic helix of vinexin alpha is necessary for a substrate stiffness-dependent conformational change in vinculin. J Cell Sci 132.

Hofbauer, H. F., Gecht, M., Fischer, S. C., Seybert, A., Frangakis, A. S., Stelzer, E. H. K., Covino, R., Hummer, G. and Ernst, R. (2018). The molecular recognition of phosphatidic acid by an amphipathic helix in Opi1. J Cell Biol 217, 3109–3126.

Horton, E. R., Humphries, J. D., James, J., Jones, M. C., Askari, J. A. and Humphries, M. J. (2016). The integrin adhesome network at a glance. J Cell Sci 129, 4159–4163.

Huang, W. Y. C., Boxer, S. G. and Ferrell, J. E., Jr. (2024). Membrane localization accelerates association under conditions relevant to cellular signaling. Proc Natl Acad Sci U S A 121, e2319491121.

Huttelmaier, S., Mayboroda, O., Harbeck, B., Jarchau, T., Jockusch, B. M. and Rudiger, M. (1998). The interaction of the cell-contact proteins VASP and vinculin is regulated by phosphatidylinositol-4,5-bisphosphate. Curr Biol 8, 479–88.

Ichikawa, T., Kita, M., Matsui, T. S., Nagasato, A. I., Araki, T., Chiang, S. H., Sezaki, T., Kimura, Y., Ueda, K., Deguchi, S. et al. (2017). Vinexin family (SORBS) proteins play different roles in stiffness-sensing and contractile force generation. J Cell Sci 130, 3517–3531.

Iyer, S. S., Agrawal, R. S., Thompson, C. R., Thompson, S., Barton, J. A. and Kusner, D. J. (2006). Phospholipase D1 regulates phagocyte adhesion. Journal of Immunology 176, 3686–3696.

Kanemaru, K., Shimozawa, M., Kitamata, M., Furuishi, R., Kayano, H., Sukawa, Y., Chiba, Y., Fukuyama, T., Hasegawa, J., Nakanishi, H. et al. (2022). Plasma membrane phosphatidylinositol (4,5)-bisphosphate is critical for determination of epithelial characteristics. Nat Commun 13, 2347.

Kassas, N., Tanguy, E., Thahouly, T., Fouillen, L., Heintz, D., Chasserot-Golaz, S., Bader, M. F., Grant, N. J. and Vitale, N. (2017). Comparative Characterization of Phosphatidic Acid Sensors and Their Localization during Frustrated Phagocytosis. J Biol Chem 292, 4266–4279.

Katoh, Y., Nakamura, K. and Nakayama, K. (2018). Visible Immunoprecipitation (VIP) Assay: a Simple and Versatile Method forVisual Detection of Protein-protein Interactions. Bio Protoc 8, e2687.

Kimura, A., Baumann, C. A., Chiang, S. H. and Saltiel, A. R. (2001). The sorbin homology domain: a motif for the targeting of proteins to lipid rafts. Proc Natl Acad Sci U S A 98, 9098–103.

Kioka, N., Ito, T., Yamashita, H., Uekawa, N., Umemoto, T., Motoyoshi, S., Imai, H., Takahashi, K., Watanabe, H., Yamada, M. et al. (2010). Crucial role of vinexin for keratinocyte migration in vitro and epidermal wound healing in vivo. Experimental Cell Research 316, 1728–1738.

Kioka, N., Sakata, S., Kawauchi, T., Amachi, T., Akiyama, S. K., Okazaki, K., Yaen, C., Yamada, K. M. and Aota, S. (1999). Vinexin: a novel vinculin-binding protein with multiple SH3 domains enhances actin cytoskeletal organization. The Journal of cell biology 144, 59–69.

Kioka, N., Ueda, K. and Amachi, T. (2002). Vinexin, CAP/ponsin, ArgBP2: a Novel Adaptor Protein Family Regulating Cytoskeletal Organization and Signal Transduction. Cell Struct Funct 27, 1–7.

Kuroda, M., Ueda, K. and Kioka, N. (2018). Vinexin family (SORBS) proteins regulate mechanotransduction in mesenchymal stem cells. Sci Rep 8, 11581.

Kurooka, T., Yamamoto, Y., Takai, Y. and Sakisaka, T. (2011). Dual regulation of RA-RhoGAP activity by phosphatidic acid and Rap1 during neurite outgrowth. J Biol Chem 286, 6832–43.

Kwarteng, D. O., Wolf, A., Langdon, M., Kassas, N., Vitale, N. and Kooijman, E. E. (2025). Cholesterol affects the binding of proteins to phosphatidic acid without influencing its ionization properties. J Lipid Res 66, 100749.

Ling, K., Doughman, R. L., Firestone, A. J., Bunce, M. W. and Anderson, R. A. (2002). Type I gamma phosphatidylinositol phosphate kinase targets and regulates focal adhesions. Nature 420, 89–93.

Lipidomics Standards Initiative, C. (2019). Lipidomics needs more standardization. Nat Metab 1, 745–747.

Lorent, J. H., Levental, K. R., Ganesan, L., Rivera-Longsworth, G., Sezgin, E., Doktorova, M., Lyman, E. and Levental, I. (2020). Plasma membranes are asymmetric in lipid unsaturation, packing and protein shape. Nat Chem Biol 16, 644–652.

Mitsushima, M., Suwa, A., Amachi, T., Ueda, K. and Kioka, N. (2004). Extracellular Signal-regulated Kinase Activated by Epidermal Growth Factor and Cell Adhesion Interacts with and Phosphorylates Vinexin. J Biol Chem 279, 34570–7.

Nagasato, A. I., Yamashita, H., Matsuo, M., Ueda, K. and Kioka, N. (2017). The distribution of vinculin to lipid rafts plays an important role in sensing stiffness of extracellular matrix. Biosci Biotechnol Biochem 81, 1136–1147.

Nakanishi, H., de los Santos, P. and Neiman, A. M. (2004). Positive and negative regulation of a SNARE protein by control of intracellular localization. Mol Biol Cell 15, 1802–15.

Omachi, T., Ichikawa, T., Kimura, Y., Ueda, K. and Kioka, N. (2017). Vinculin association with actin cytoskeleton is necessary for stiffness-dependent regulation of vinculin behavior. PLoS One 12, e0175324.

Sakata, K., Kioka, N., Ueda, K. and Kimura, Y. (2024). The ATPase activity of ABCA1 is increased by cholesterol in the presence of anionic lipids. J Biochem 175, 599–609.

Saltel, F., Mortier, E., Hytonen, V. P., Jacquier, M. C., Zimmermann, P., Vogel, V., Liu, W. and Wehrle-Haller, B. (2009). New PI(4,5)P2-and membrane proximal integrin-binding motifs in the talin head control beta3-integrin clustering. The Journal of cell biology 187, 715–31.

Shindou, H., Koso, H., Sasaki, J., Nakanishi, H., Sagara, H., Nakagawa, K. M., Takahashi, Y., Hishikawa, D., Iizuka-Hishikawa, Y., Tokumasu, F. et al. (2017). Docosahexaenoic acid preserves visual function by maintaining correct disc morphology in retinal photoreceptor cells. J Biol Chem 292, 12054–12064.

Shiozaki, K., Takahashi, K., Hosono, M., Yamaguchi, K., Hata, K., Shiozaki, M., Bassi, R., Prinetti, A., Sonnino, S., Nitta, K. et al. (2015). Phosphatidic acid-mediated activation and translocation to the cell surface of sialidase NEU3, promoting signaling for cell migration. FASEB J 29, 2099–111.

Speranza, F., Mahankali, M., Henkels, K. M. and Gomez-Cambronero, J. (2014). The molecular basis of leukocyte adhesion involving phosphatidic acid and phospholipase D. J Biol Chem 289, 28885–97.

Tachibana, H., Minoura, K., Omachi, T., Nagao, K., Ichikawa, T., Kimura, Y., Kono, N., Shimanaka, Y., Arai, H., Ueda, K. et al. (2023). The plasma membrane of focal adhesions has a high content of cholesterol and phosphatidylcholine with saturated acyl chains. J Cell Sci 136.

Umemoto, T., Tanaka, K., Ueda, K. and Kioka, N. (2009). Tyrosine phosphorylation of vinexin in v-Src-transformed cells attenuates the affinity for vinculin. Biochem Biophys Res Commun 387, 191–5.

Wang, H. B., Dembo, M. and Wang, Y. L. (2000). Substrate flexibility regulates growth and apoptosis of normal but not transformed cells. Am J Physiol Cell Physiol 279, C1345–50.

Wang, R., Bi, J., Ampah, K. K., Zhang, C., Li, Z., Jiao, Y., Wang, X., Ba, X. and Zeng, X. (2013). Lipid raft regulates the initial spreading of melanoma A375 cells by modulating beta1 integrin clustering. Int J Biochem Cell Biol 45, 1679–89.

Watanabe, H., Yokozeki, T., Yamazaki, M., Miyazaki, H., Sasaki, T., Maehama, T., Itoh, K., Frohman, M. A. and Kanaho, Y. (2004). Essential role for phospholipase D2 activation downstream of ERK MAP kinase in nerve growth factor-stimulated neurite outgrowth from PC12 cells. J Biol Chem 279, 37870–7.

Yamashita, H., Ichikawa, T., Matsuyama, D., Kimura, Y., Ueda, K., Craig, S. W., Harada, I. and Kioka, N. (2014). The role of the interaction of the vinculin proline-rich linker region with vinexin α in sensing the stiffness of the extracellular matrix. J Cell Sci 127, 1875–86.

Yogurtcu, O. N. and Johnson, M. E. (2018). Cytosolic proteins can exploit membrane localization to trigger functional assembly. PLoS Comput Biol 14, e1006031.

Yu, F. X., Zhao, B., Panupinthu, N., Jewell, J. L., Lian, I., Wang, L. H., Zhao, J., Yuan, H., Tumaneng, K., Li, H. et al. (2012). Regulation of the Hippo-YAP pathway by G-protein-coupled receptor signaling. Cell 150, 780–91.

Zhang, F., Wang, Z., Lu, M., Yonekubo, Y., Liang, X., Zhang, Y., Wu, P., Zhou, Y., Grinstein, S., Hancock, J. F. et al. (2014). Temporal production of the signaling lipid phosphatidic acid by phospholipase D2 determines the output of extracellular signal-regulated kinase signaling in cancer cells. Mol Cell Biol 34, 84–95.

